# Searching for generalists: a growth-based framework for assessing phylogenetically diverse soil bacteria across the industrial inoculant production pipeline

**DOI:** 10.64898/2026.12.07.771997

**Authors:** Lauren M. Hemara, Matthew G. Bakker, Ivan J. Oresnik, George C. diCenzo, Terrence H. Bell

**Affiliations:** Department of Physical & Environmental Sciences, University of Toronto Scarborough, Toronto, Ontario, Canada; Department of Microbiology, University of Manitoba, Winnipeg, Manitoba, Canada; Department of Biology, Queen’s University, Kingston, Ontario, Canada

**Keywords:** Agricultural inoculants, Biofertilizer, Microbial inoculant, Sustainable agriculture

## Abstract

Microbial inoculants could shift agriculture towards enhanced sustainability by reducing reliance on chemical fertilizers and pesticides, and enhancing soil and plant health in ways that synthetic inputs cannot. However, many inoculants suffer from unpredictable establishment and in-field function. To overcome this uptake barrier, we must focus on environmental compatibility - specifically with respect to conditions inoculants will be exposed to during industrial production. Current inoculant development efforts focus on desired plant growth-promoting traits. However, an effective inoculant must also have high fitness across highly variable production and application landscapes - including the industrial production pipeline and recipient fields. With 197 isolates from the recently-established Canadian Collection of Agricultural Soil Microbes - representing over 60 genera - we sought to evaluate microbial performance in several often-overlooked environments of the industrial pipeline: batch cultivation, storage, and in-soil application. We developed a growth-based framework to assess microbial performance across production stages, categorizing potential inoculants as industrial pipeline generalists or single-stage specialists. We observed diverse performance outcomes across environments. Interestingly, many isolates are pipeline generalists, including diverse taxa with industrial potential that is similar to (or better than) commonly commercialized taxa. This screening approach demonstrates the importance of explicitly evaluating environmental compatibility of candidate strains for inoculum development, given that these traits cannot be easily predicted from a microbe’s taxonomic identity. This research also demonstrates the likelihood of inoculant success without modification, identifying a number of pipeline generalists with strong potential for commercial development - particularly within the genera *Pseudomonas* and *Arthrobacter.* Ultimately, this framework provides a scalable approach to screen large culture collections for habitat generalists that are well suited to industrial production, across any biotechnology context where effective microbial products must be suited to diverse production and application environments.

## Introduction

Conventional agriculture relies heavily on chemical fertilizers and pesticides to reliably boost crop yields, but at substantial environmental cost. Fertilizer production and application contribute significantly to greenhouse gas emissions (Menegat et al., 2022) and excessive nutrient loading in agricultural soils causes eutrophication of surrounding environments (Carvalho, 2017). Broad-spectrum pesticides can harm biodiversity and reduce ecosystem functions (Pérez-Méndez et al., 2020; Gunstone et al., 2021; Devi et al., 2022), as well as negatively impact plant-microbe relationships, suppressing symbiotic nitrogen fixation (Fox et al., 2007). Applying putatively beneficial microbes as inoculants offers an alternative strategy for promoting plant growth (O’Callaghan, 2016; Compant et al., 2025). However, a major barrier to the widespread uptake of this technology remains; despite over a century of interest and development, inoculants often fail to establish or function reliably in the field (Kaminsky and Bell, 2022; Albright et al., 2022; Salomon et al., 2022; Koziol et al., 2025). Similarly, demonstrated plant growth benefits that are identified in lab or controlled greenhouse settings do not reliably translate into predictable yield increases in the field (Smyth et al., 2011; Bacilio et al., 2017). For inoculants to become viable alternatives to chemical inputs, we must better translate *in vitro* potential into consistent in-field success (Salomon and Watts-Williams, 2025; Hemara et al., 2026).

Historically, inoculant development efforts have prioritised screening for plant-growth promoting (PGP) traits like nitrogen fixation or nutrient solubilisation (Glick, 2012; Owen et al., 2015). Yet truly effective inoculants need more than just the right PGP traits. They must survive (if not thrive) across the diverse, but often overlooked, environments of the industrial production pipeline - from batch cultivation to formulation, storage, and, ultimately, application in diverse recipient soils and fields (Kaminsky et al., 2019; Hemara et al., 2026). These varied environments and conditions likely require a wide niche breadth and potentially opposing traits (Kaminsky et al., 2019). Moreover, a successful inoculant would not only need to be a generalist *across* the diverse habitat types of the production pipeline, but also a generalist *within* a given habitat (Bell and Bell, 2021), tolerating a range of physicochemical conditions in soil, for instance. Microbiome sequence data has projected whether taxa might be specialists or generalists on the basis of how many habitats they occupy, but this is typically correlative and does not test the actual performance traits of diverse microbes (Barberan et al., 2014; Hernandez et al., 2023; Mariadassou et al., 2015; Richards et al., 2024; Sriswasdi et al., 2017). Moreover, this fails to appreciate the very wide strain-level diversity that frequently exists within each taxon. While some studies have characterized the growth or survival of specific inoculants within single habitats - such as in batch culture (Vyas et al., 2014; Posada-Uribe et al., 2015; Khanghahi et al., 2018; Ren et al., 2018; Bagheri et al., 2022; Trujillo-Roldán et al., 2013) or soil (Bishop et al., 2014; Wigley et al., 2016; Kaminsky and Bell, 2022; Papin et al., 2024; Torres et al., 2025) - there is a clear absence of research comparing the performance of diverse candidate inoculants across relevant habitats to determine their broader environmental compatibility.

In this work, we evaluated microbial performance across the often-overlooked environments of the industrial pipeline: batch cultivation, storage, and in-soil application. We developed a growth-based framework to assess microbial survival across key environments and demonstrated this approach with a diverse panel of isolates from the recently established Canadian Collection of Agricultural Soil Microbes (CCASM). In doing so, we sought to measure niche breadth of strains across habitats, and then compare niche breadth across strains, to identify industrial pipeline generalists (i.e., strains that can perform well in all environments) or specialists (i.e., those that perform well in only a single production stage). For candidate microbial inoculants, industrial pipeline generalism may be one potential indicator of commercial viability. We hypothesized that:

- For most individual strains, high performance in one environment would be accompanied by a poorer performance in other environments (i.e., trade-offs exist).
- Industrial pipeline generalists would be ’Jack of all trades, master of none’, never outperforming the single-stage specialists in any given industrial environment.
- Diverse soil bacterial taxa will have comparable (or superior) industrial potential to the few genera currently dominating existing commercial products.

## Materials and methods

### Microbiological methods

Isolates were sourced from the Canadian Collection of Agricultural Soil Microbes (CCASM). All isolates were grown in 3 ml tryptic soy broth (TSB; T8907, Sigma-Aldrich) on an orbital shaker (c) at 200 rpm and 28°C in 50 ml polypropylene centrifuge tubes (VWR International, Canada). Fast-growing isolates were grown overnight and slow-growing isolates were cultured for 2-3 days until optically cloudy before use in downstream growth assays.

### In-culture growth assay

From ’overnight’ cultures, isolates were diluted to an initial optical density at 600 nm (OD_600_) of 0.01 in 200 µL tryptic soy broth (TSB), with three technical replicates per isolate. OD_600_ was measured every 15 minutes over a 24-hour period using a multifunctional microplate reader (BioTek Synergy H1 and Biotek Epoch 2 platforms; Agilent Technologies, Santa Clara, CA, USA). Area under the curve (AUC) was calculated using the *gcplyr* package (version 1.11.0; Blazanin, 2024).

### Desiccation assay

Desiccation tolerance was assessed by drying 50 µL of culture from each well in a sterile microplate immediately following the initial in-culture growth assay in a Secador Desiccator chamber (SP Bel-Art, USA) at room temperature and <20% relative humidity. After 13 d of storage, dried cultures were rehydrated in 200 µL TSB, the OD_600_ of the resuspended cells was measured, and the suspensions were normalized to an OD_600_ of 0.01. In-culture growth was assessed over 24 hours as detailed above. The AUC post-rehydration was divided by the initial AUC from the original growth assay to calculate a reactivation rate (%).

### In-soil growth assay

In-soil growth of individual isolates was measured using CO_2_ production rate (µg CO_2_-C/g/h) as a proxy with a MicroResp™ system (Campbell et al., 2003; Wigley et al., 2016). Gray brown luvisol soil (Geng et al., 2025) was collected from the University of Toronto Scarborough Campus Farm, Toronto, Canada. Soil was sieved to 2mm using a standard brass sieve and autoclaved for 45 min at 121°c and 20 psi three times, with 24 h incubation at room temperature between each cycle (King et al., 2024). Sterile soil was aliquoted into 96 Well 1.2 ml deepwell plates (Abgene™, Thermo Scientific) using the MicroResp™ Filing Device and autoclaved to ensure sterility (for 15 min at 121°c and 20 psi). Overnight microbial cultures were grown in TSB, pelleted by centrifugation at 5000 g for 3 min, resuspended in sterile 10 mM MgCl2, and diluted to an OD_600_ of 1. Thirty µL of culture was added to each well (with 4 technical replicates) and the deepwell plates were incubated for 24 hours at 25°C. Following incubation, 50 µL of sterile water was added to hydrate the soil. Plates were sealed to a gel-trap colorimetric detection plate, clamped, and incubated for 4 h at 25°C (Campbell et al., 2003). The colorimetric detection plate was measured at OD_572_ to calculate CO_2_ production rate following the formula in Campbell et al. (2003).

### Data visualization

Data visualization was conducted in R (R Core Team, 2024), and figures were produced using the packages *ggplot2* (version 3.5.2; Wickham, 2016) and *ggpubr* (version 0.3.0; Kassambara, 2017). 3D visualisations were produced with *plotly* (version 4.10.4; Sievert, 2020). A Shapiro-Wilks test was used to assess normality, and the stats_compare_means() function from the *ggpubr* package was used to conduct non-parametric Kruskal-Wallis tests. Where omnibus P-values were significant, pairwise post-hoc comparisons were performed with Dunn’s test using the *rstatix* package (version 1.1.0(Kassambara, 2026), with P-values adjusted for multiple testing using the Benjamini-Hochberg false discovery rate procedure. Plots were exported from R as PNG and PDF files and prepared for publication in Adobe Illustrator (Adobe Inc.).

## Results and Discussion

Evaluation of 197 CCASM isolates - representing over 100 species, 60 genera, and eight classes - revealed that diverse soil-derived genera exhibit a wide breadth of performance outcomes across key environmental axes (Fig. 1). Interestingly, taxonomy alone was not always predictive of performance. *Gammaproteobacteria* has the highest media in-culture growth of any class (Fig. 1B), and two genera belonging to this class - *Pantoea* and *Pseudomonas* - have the highest median and overall in-culture growth, respectively (Fig. 1E). However, while *Betaproteobacteria* had the highest median in-soil respiration (Fig. 1D), the top-performing outliers - *Pseudomonas* and *Arthrobacter* - belong to other classes (Fig 1G). Benchmarking an isolate’s mean in-culture growth, reactivation rate, and in-soil growth to the global interquartile range (indicated in grey; Fig 1B-G) allowed us to categorize each isolate’s pipeline performance (Fig. 2). Nearly half of the isolates (48.9%; n=97) were classified as pipeline generalists (Fig. 2A), meaning their performance was above the 25^th^ percentile in all three environments. Of these pipeline generalists, 23.7% (23 out of 97) were classified as strong pipeline generalists, performing above the 75^th^ percentile in two out of the three environments and above the 25^th^ percentile in the third environment (Fig. 2A). Notably, no isolate performed above the 75^th^ percentile across all three environments, consistent with our hypothesis that top-performing isolates in one environment generally display lower performance in at least one other environment (Fig. 2C-E).

**Figure 1.**
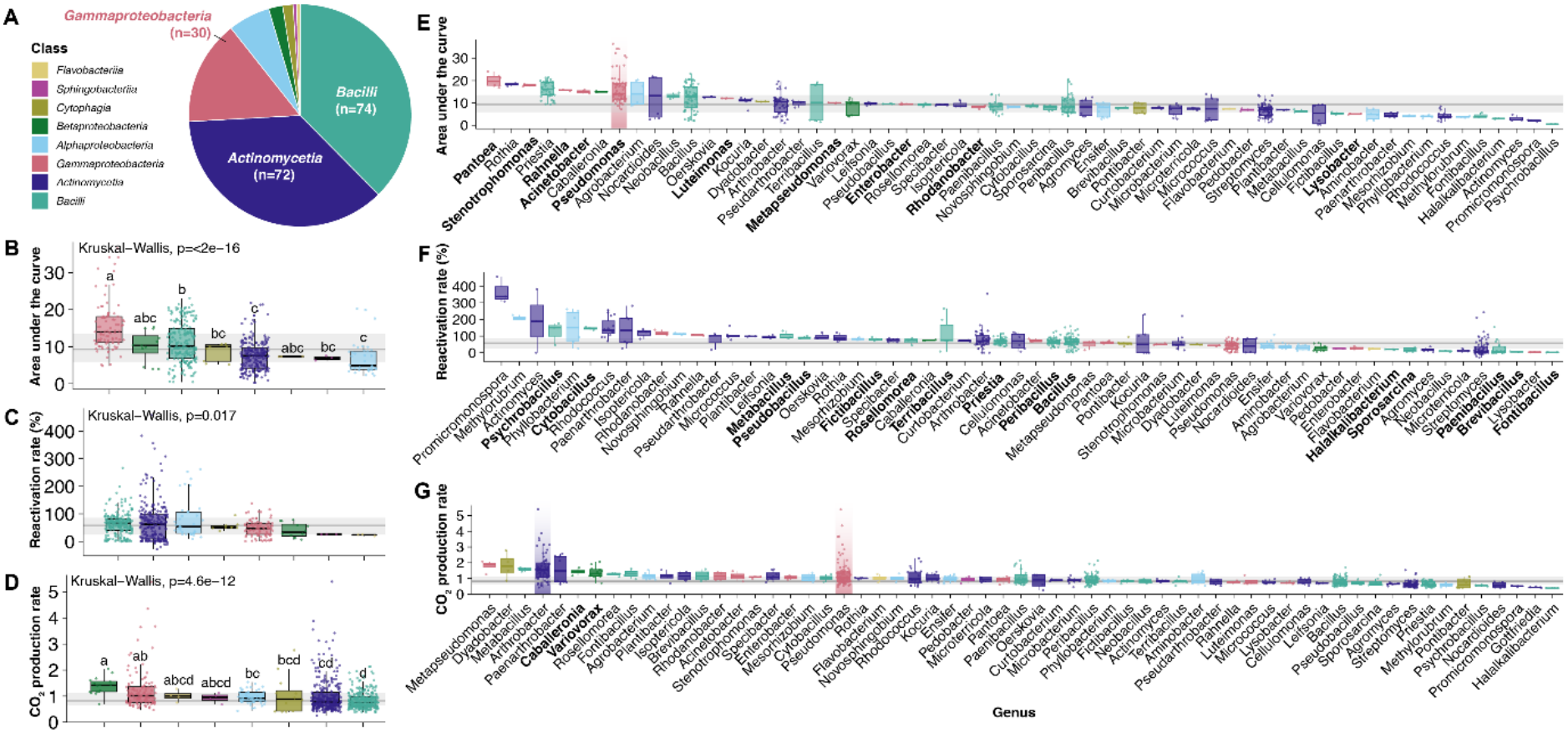
Diverse performance outcomes are observed across key industrial environments. (A) 197 isolates, distributed across eight bacterial classes, were evaluated from the Canadian Collection of Agricultural Microbes. Median performance grouped by class (B-D) and genus (E-G) is displayed. Grey boxes and dark grey lines represent the global interquartile range and median for each assay, respectively. Points indicate individual technical replicates, with three (B,C,E,F) or four (D, G) replicates per isolate. Points in excess of this indicate >1 strain tested within that taxonomic group. (B, E) In-culture growth was assessed over 24 h in tryptic soy broth (TSB) from an initial optical density at 600 nm (OD_600_) of 0.01. (C, F) In-culture growth post-desiccation was assessed over 24 h from an initial OD_600_ of 0.01. The reactivation rate (%) was calculated by comparing the original AUC to the AUC following reactivation after 13 days of desiccation. (D, G) CO_2_ production rate (µg CO_2_-C/g/h) was measured on a MicroResp™ platform (Campell et al. 2003) as a proxy for immediate in-soil growth. (B-D) Classes with different letters are significantly different at α ≤ 0.05, as determined by Dunn’s non-parametric all-pairs comparison test. (E-G) Genera of interest, which contain isolates with high performance in a given environment, are highlighted. Genera which belong to the class with the highest median performance in a given environment are bolded.

**Figure 2.**
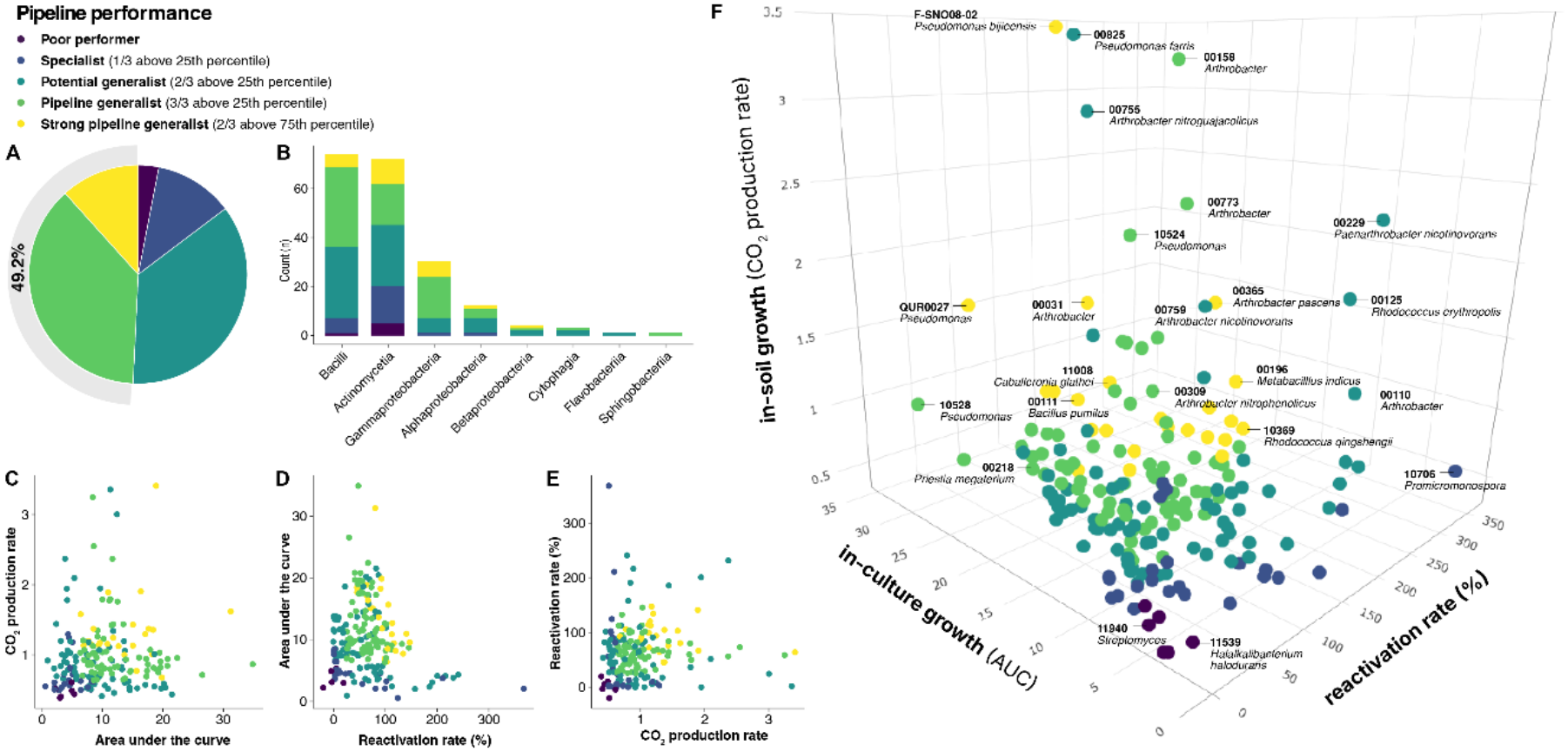
Many isolates are industrial pipeline generalists. Pipeline performance was scored by comparing each isolate’s mean in-culture growth (AUC), reactivation rate, and CO_2_ production rate to the global interquartile range (Fig. 1). Colours indicate the pipeline performance category. (A) The proportion of isolates evaluated (n=197) assigned to each performance category. (B) The distribution of performance classifications across bacterial classes. (B-D) Two-dimensional and (F) three-dimensional comparisons of in-culture growth, desiccation tolerance, and in-soil growth. Each point represents the mean for a given isolate; isolates of interest are annotated.

Pipeline generalists spanned diverse taxonomic categories (Figs. 2B, 3A), highlighting unexplored inoculant potential beyond the few soil bacterial taxa that currently dominate commercial products, such as the genera *Bacillus, Priestia* (formerly classified as *Bacillus),* and *Pseudomonas* (O’Callaghan et al., 2022; Compant et al., 2025; Singh et al., 2026; Hemara et al., 2026). While these commonly commercialized genera represented 40% of the pipeline generalists identified (Fig. 3A), taxonomy alone did not guarantee strong pipeline performance (Fig. 3B-C). Among 21 *Pseudomonas* isolates (representing >15 species), 71% were pipeline generalists, 20% of which were strong pipeline generalists (Fig. 3A). Similarly, 75% of the 23 *Bacillus* spp. screened (representing >9 species) were pipeline generalists, 22% of which were strong pipeline generalists (Fig. 3A). Interestingly, while 40% of *Priestia* isolates (n=15) screened were pipeline generalists, there were no strong pipeline generalists identified. Of note, *Arthrobacter* - an actinomycete currently underrepresented in commercial products (Compant et al., 2025; Hemara et al., 2026) - had a much higher proportion of strong pipeline generalists (33%) and pipeline generalists (33%), highlighting its potential for industrial production and commercialization (Figs. 2F, 3A).

**Figure 3.**
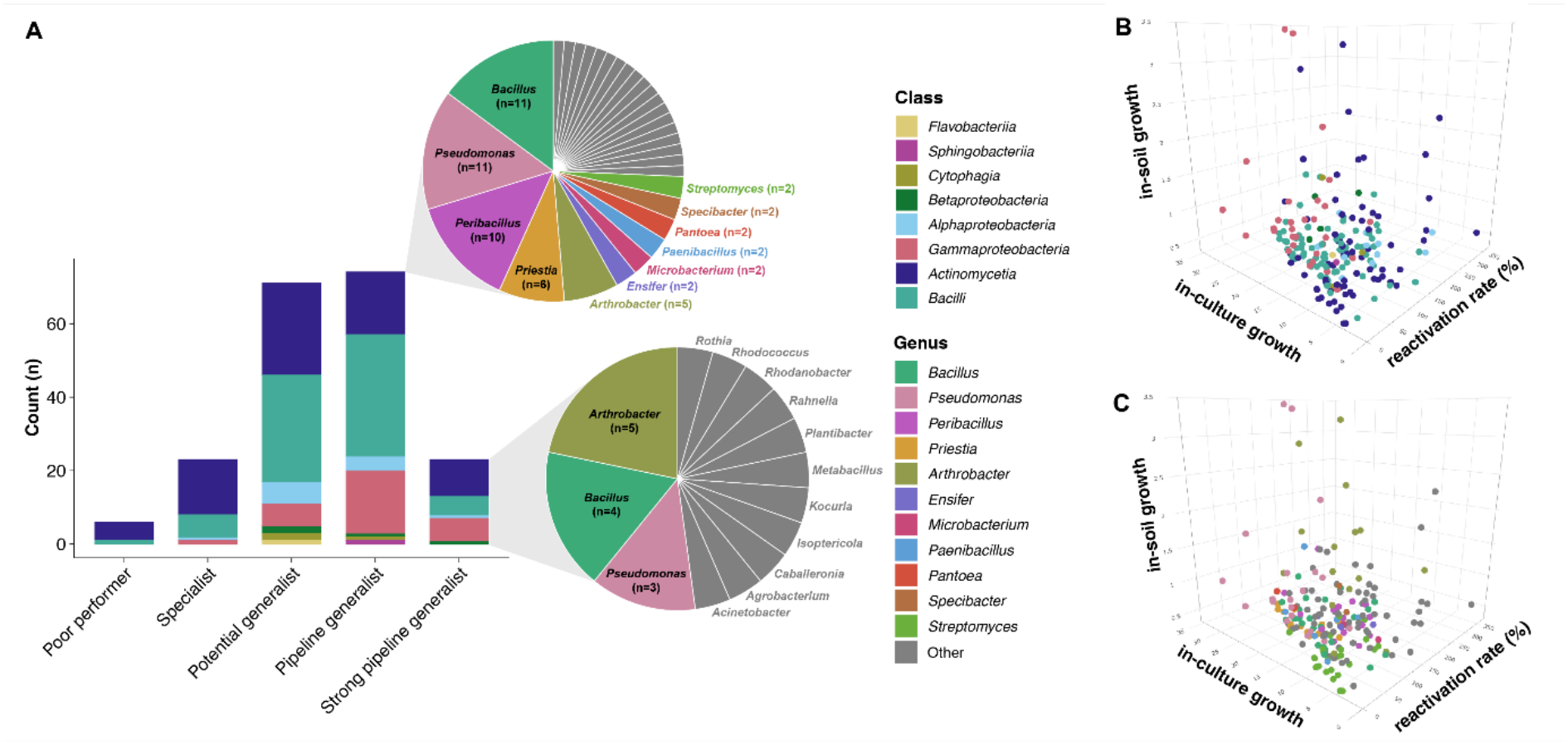
*Pseudomonas, Arthrobacter* and numerous bacilli genera appear to be common pipeline generalists. (A) The stacked bar graph indicates the frequency of each class in each performance category. Genera occurring multiple times in either the pipeline generalist or strong pipeline generalist categories are highlighted in the pie chart. Three-dimensional plot of in-culture growth, desiccation tolerance, and in-soil growth, with colours indicating (B) class or (C) key genera as highlighted in (A).

High performance was highly strain-specific, as exemplified by *Pseudomonas.* Although *Pseudomonas* was never the top genus based on median performance, outlier isolates consistently exhibited the strongest performance in both culture and soil environments (Fig. 1E, G). For instance, *Pseudomonas bijieensis* (F-SNO8-2) achieved the highest in-soil respiration of any isolate (Figs. 1G, 2F), while two different *Pseudomonas* isolates (CCASM 10528 and QUR027) were the top-performers for in-culture growth (Figs. 1E, 2F).

Conversely, several taxa were categorized as "poor performers", failing to perform above the 25th percentile in *any* environment or surpass uninoculated controls (Fig. 2F). Poor performers included isolates such as *Halalkalibacterium halodurans* (CCASM 11539) and a number of *Streptomyces* spp., including *Streptomyces hirsutus* (CCASM 11940; Figs. 2F, 3C). One caveat is that these performance-based metrics evaluate immediate in-culture and in-soil growth. Fast growth across environments is a commercially desirable trait, which likely also plays a role in the competitive fitness of these strains in the field post-introduction (Verbruggen et al., 2012). However, given more time, these poor performers might eventually reach comparable population densities to the faster-growing isolates and demonstrate pipeline competence. Furthermore, screening for pipeline compatibility under ’standard’ conditions may inadvertently filter out stress-tolerant inoculants with traits and functions other taxa may lack. For instance, *Halalkalibacterium halodurans* (as suggested by its name) could make up for its lack of pipeline generalism with its potential alkalophilic nature and salt tolerance, making it valuable in the field under abiotic stress conditions (Boyer et al., 1973). Similarly, while only two of the 24 *Streptomyces* isolates screened were pipeline generalists (CCASM 10666 and 10190; Fig. 3F), *Streptomyces* has been associated with improved plant growth and resilience under drought (Abbasi et al., 2020; Liu et al., 2024; Fonseca-Garcia et al., 2025; Fitzpatrick et al., 2026). Adaptive laboratory evolution (ALE) could attempt to improve the growth of poor performers across key environments by repeatedly cycling them through the full pipeline (Hemara et al., 2026), transforming poor performers into commercially viable inoculants. However, whether these poor-performing isolates are amenable to ALE remains to be seen. Difficult-to-grow strains may also prove difficult-to-evolve. Take *Streptomyces,* for example their slower growth rates (Fig. 1E) and filamentous in-culture phenotypes would inevitably extend experimental timelines and require more processing between passages, which may inadvertently impose tighter bottlenecks.

This study provides a scalable, growth-based framework for rapidly screening industrially relevant traits to identify putative generalists that are compatible with both industrial and field conditions. While growth alone does not guarantee function or efficacy *in situ,* this research also demonstrates the likelihood of inoculant success without modification, identifying several pipeline generalists - particularly within *Pseudomonas* and *Arthrobacter* - that thrive across these environments, providing an essential starting point for commercial development. This approach could be scaled to screen existing commercial products and diverse culture collections to identify microbes that are well suited to industrial production. While screening for functions of interest remains essential, this has been the preeminent focus of existing literature and industrial screening pipelines. We suggest that the performance-based phenotyping developed in this work should be integrated alongside traditional functional evaluations and genomic screening for functional potential. Our findings highlight that pipeline generalism - which is likely essential for commercial viability - is not easily predicted from a microbe’s taxonomic classification, despite some taxonomic groups being enriched for pipeline generalists. At broad levels, we may be able to predict which isolates are well, or poorly, suited to industrial production. However, we observe significant variation in pipeline generalism within classes (e.g., *Bacilli),* genera (e.g., *Pseudomonas),* and even species (e.g., *Priestia megaterium)* - and, thus, variation in commercial viability. This underscores the necessity of assessing microbial fitness across environments during inoculant development. Ultimately, this approach will help identify novel candidate inoculants that are truly compatible with the heterogenous environments of industrial production and in-field application, translating to better efficacy than inoculants currently on the market.

## Acknowledgements and Funding Statement

We thank Raveena Manikku Badu, Kristy Moniz, Rebecca Doyle, and Emily Perry for sharing strains from the Canadian Collection of Agricultural Microbes prior to their publication. We thank Bianca Bushell and Sarah Farhan for their technical support with microbial cultivation. This research was supported by the "Bio-inoculants for the promotion of nutrient use efficiency and crop resiliency in Canadian agriculture" project funded by the Government of Canada through Genome Canada and Genome Prairie (CSAFS-ICT 19308), the Government of Ontario through an Ontario Research Fund - Interdisciplinary Challenge Teams (ORF-ICT) - Climate Action Genomics Initiative grant (File ICT 19308), and by a contribution agreement through The Sustainable Canadian Agricultural Partnership (project T01035) through the Province of Manitoba.

